# WNT signaling across a tissue boundary coordinates endocycling in the *Drosophila* proventriculus

**DOI:** 10.64898/2026.12.14.772951

**Authors:** Ben Ewen-Campen, Norbert Perrimon

**Affiliations:** Department of Genetics, Blavatnik Institute, Harvard Medical School, Boston, MA 02115, USA; Howard Hughes Medical Institute, Boston, MA 02115, USA

## Abstract

The *Drosophila* proventriculus is a bulb-shaped organ at the foregut-midgut boundary which produces the peritrophic membrane. Ligands and receptors for multiple highly conserved signaling pathway components are expressed in this tissue, but their functional roles remain unknown. Here, we show that multiple WNT ligands signal across the midgut-foregut juncture to regulate a population of continually endocycling cells. w*g* and *wnt6* function redundantly to promote endocycling, whereas *wnt4* serves as a negative regulator. Together, these results demonstrate that multiple WNT ligands signal across the midgut-foregut boundary to homeostatically regulate endocycling in the proventriculus.

## Description

The *Drosophila* midgut is bounded at the posterior by a border with the hindgut, and at the anterior by a border with the foregut, and both borders are enriched for the expression of ligands and receptors for important cell signaling pathways including WNT signaling (Ewen-Campen et al., 2026; Sawyer et al., 2017; Tian et al., 2016; Zhu et al., 2024). The foregut-midgut border falls within a bulb-shaped organ called the proventriculus, which serves as the site of production for a protective lining of the midgut called the peritrophic membrane (King, 1988). We have previously shown that the proventriculus contains a population of specialized chitin-producing cells (“Zone 4”) that continually endocycle throughout the fly’s life, increasing in ploidy to maintain synthetic output as neighboring Zone 4 cells are lost to aging (Ewen-Campen et al., 2026). These endocycling cells sit immediately posterior to the midgut-foregut border, and the signaling pathways that regulate their cell cycle activity are unknown.

To identify candidate signaling pathways that regulate endocycling in Zone 4, we investigated a previously published single nuclei RNAseq (snRNAseq) atlas (Ewen-Campen et al., 2026). We used the FlyPhoneDB bioinformatic tool (Liu et al., 2021; Qadiri et al., 2025) to identify candidate ligand-receptor interactions within the proventriculus, and visualized the *in silico* expression patterns using the FlyAnatoView tool (Hu et al., 2026). This *in silico* analysis demonstrated that multiple WNT ligands (*wg, wnt4*, and *wnt6*) are highly enriched in Zone 4 and nearby, and that the downstream pathway reporter *Fz3* is enriched in the cells immediately adjacent to Zone 4, in a cell population 1-2 cell diameters wide called Zone 3-4 border cells (Ewen-Campen et al., 2026) (Figure A). This is consistent with previous reports that the Wg ligand is specifically enriched in Zone 4 (Ewen-Campen et al., 2026; Singh et al., 2011) and that other WNT ligands are not expressed in this tissue.(Ewen-Campen et al., 2020)

Consistent with these *in silico* expression predictions, immunostaining of the adult proventriculus confirmed that the Wg ligand is expressed in Zone 4, while *Fz3::RFP* expression is enriched in the foregut cells immediately adjacent to them, suggesting a model in which ligands are secreted from Zone 4 (midgut) and signal to Zone 3-4 border cells (foregut) (Figure B). We used a Zone 3-4 Border-specific Gal4 driver (*Lgr1-Gal4, tubGal80*^*ts*^, *UAS:2XEGFP*) to drive *RNAi* against *armadillo* (*arm*), the *Drosophila* ortholog of β-catenin, which reduces downstream WNT signaling activity (Figure C, left)(Clevers and Nusse, 2012; MacDonald et al., 2009; Nusse and Clevers, 2017). Knocking down WNT signaling in these cells, adjacent to the endocycling cells themselves, nearly abolished endocycling in Zone 4 (Figure C, right). This indicates that WNT signaling promotes these Zone 3-4 border cells to act non-cell autonomously to regulate endocycling in Zone 4.

*In vivo* split-Gal4 expression analysis of *wg, wnt4*, and *wnt6* confirmed that all three ligands are co-expressed in Zone 4, and that *wg* and *wnt6* are additionally co-expressed in Zone 5 (Figure D). To functionally test which ligands activate WNT signaling in Zone 3-4 border cells, we used single- and double-RNAi experiments (Barrio and Milán, 2020; Ewen-Campen et al., 2020). Single knockdown of *wg* or *wnt6* did not significantly impact endocycling in Zone 4, but double RNAi against *wg+wnt6* abolished endocycling (Figure E,F), indicating that these two ligands function redundantly to positively regulate endocycling. In contrast, *wnt4 RNAi*, whether alone or in combination with *wg RNAi*, significantly increased endocycling, suggesting that *wnt4* serves as a negative regulator of endocycling in this tissue (Figure E,F). Altogether, these results demonstrate that multiple WNT ligands signal from Zone 4 (midgut) to Zone 3-4 border cells (foregut), and that WNT pathway activation in these latter cells ultimately promotes a specific level of endocycling in Zone 4.

Interestingly, a previous study of these three WNT ligands found that, in the context of the developing wing disc, *wg* and *wnt6* act redundantly to promote growth while *wnt4* is a negative regulator of growth (Barrio and Milán, 2020). Our results suggest that this signaling architecture may be conserved in the proventriculus as well. Our results also suggest that there is signal relayed from Zone 3-4 border cells back to Zone 4 to promote endocycling. A possible candidate for this signal is juxtacrine Notch signaling, which we show in a separate publication serves to regulate the endocycle in this tissue as well. Our results illustrate how cell signaling across a tissue border can coordinate a continual, homeostatic process in an adult tissue.

**Figure.**
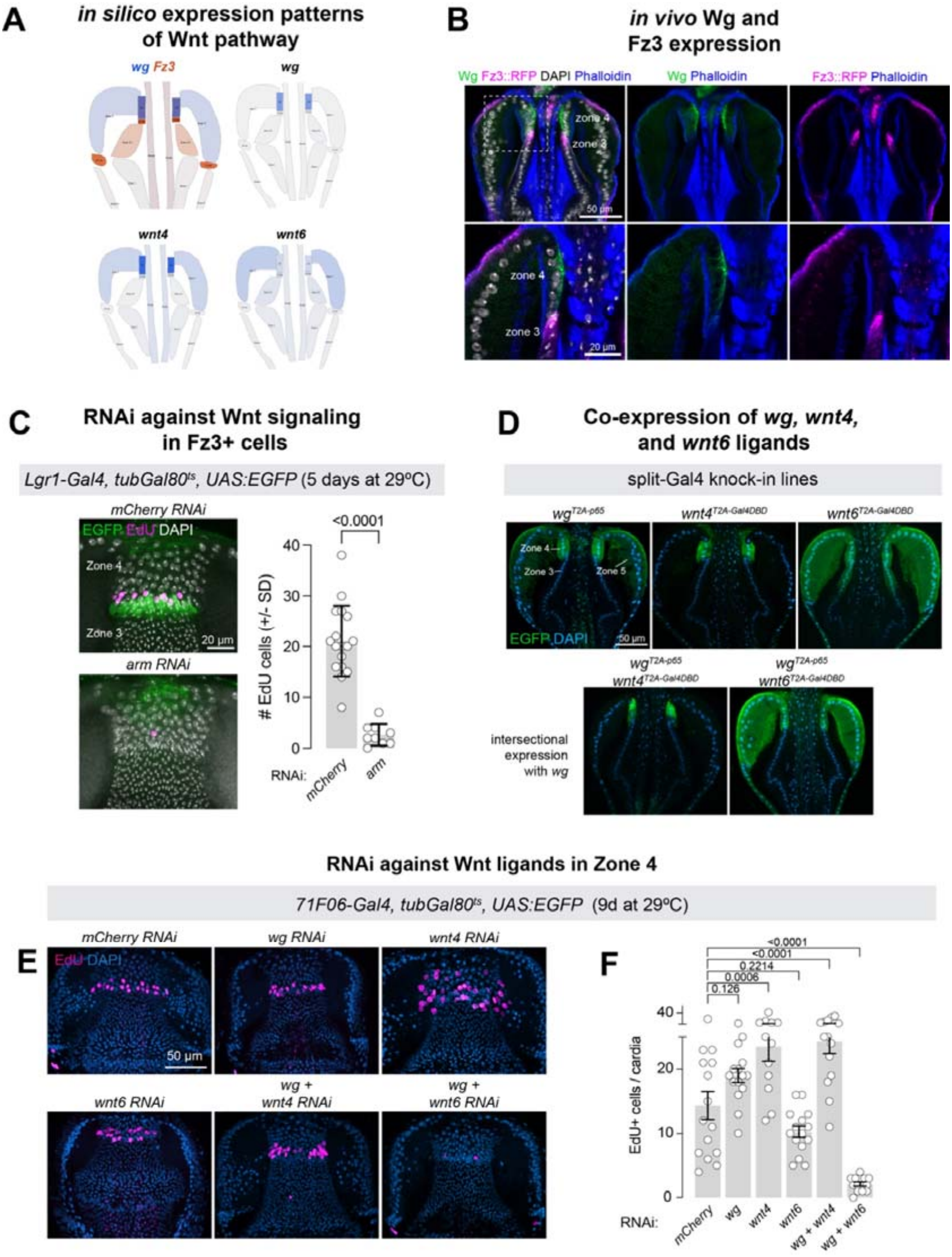
WNT signaling via *wg, wnt4*, and *wnt6* signal across the mesoderm-endoderm border to regulate endocycling in the *Drosophila* proventriculus. (A) *In silico* predictions of *wg, wnt4, wnt6* ligands and *Fz3* (downstream reporter) expression patterns, based on a single nuclei atlas. (B) *In vivo* expression of Wg protein expression in Zone 4 and Fz3::RFP pathway reporter expression in Zone 3-4 border cells. Images are confocal z-slices; bottom row shows higher magnification. (C) RNAi against WNT pathway member *arm* in Zone 3-4 border cells significantly decreases endocycling in Zone 4. Statistical test is a student’s t-test. (D) *In vivo* expression and co-expression of *wg, wnt4* and *wnt6* in the proventriculus using split-Gal4 reporters. Tow row shows split-Gal4 lines crossed to ubiquitous split-Gal4 reporter construct driven by *tubulin* promoter, bottom row shows co-expression with *wg::*split-Gal4. (E) RNAi against WNT ligands in the proventriculus. *wg* and *wnt6* are redundantly required for endocycling, while *wnt4-RNAi* is a negative regulator of this process. (F) Quantification of experiment shown in E. Statistical tests are ordinary one-way ANOVA.

## Methods

*Drosophila melanogaster* were maintained on standard lab food, at 18ºC, 25ºC or 29ºC as indicated in the text. *In silico* gene expression diagrams were made using a pre-publication prototype of the FlyAnatoView tool described in (Hu et al., 2026). For immunohistochemistry, tissues were dissected in 1X phosphate buffered saline (PBS), fixed for 20-30 minutes in 4% paraformaldehyde in 1xPBS, and permeabilized using 1xPBS supplemented with 0.3% Tween (PBST). Normal goat serum (5%) was used as a blocking agent, using primary and secondary antibodies described in the Reagent Table. To characterize the expression patterns of WNT ligand split-Gal4 lines alone, these lines were crossed to ubiquitously-expressed “split-Gal4 reporter” lines as described in (Ewen-Campen et al., 2024). For RNAi crosses, flies were reared at 18ºC to silence RNAi during development, then shifted to 29ºC for either five days (*arm* RNAi) or nine days (WNT ligand RNAi) prior to dissection. For the final two days at 29ºC, flies were transferred to EdU+ food, and EdU labeling was detected and analyzed as described in (Ewen-Campen et al., 2026). Guts were mounted in Vectashield (Vector Labs) and imaged on a Zeiss LSM980 confocal microscope through the Microscopy Resources of the North Quad (MicRoN) facility at Harvard Medical School.

## Reagent Table

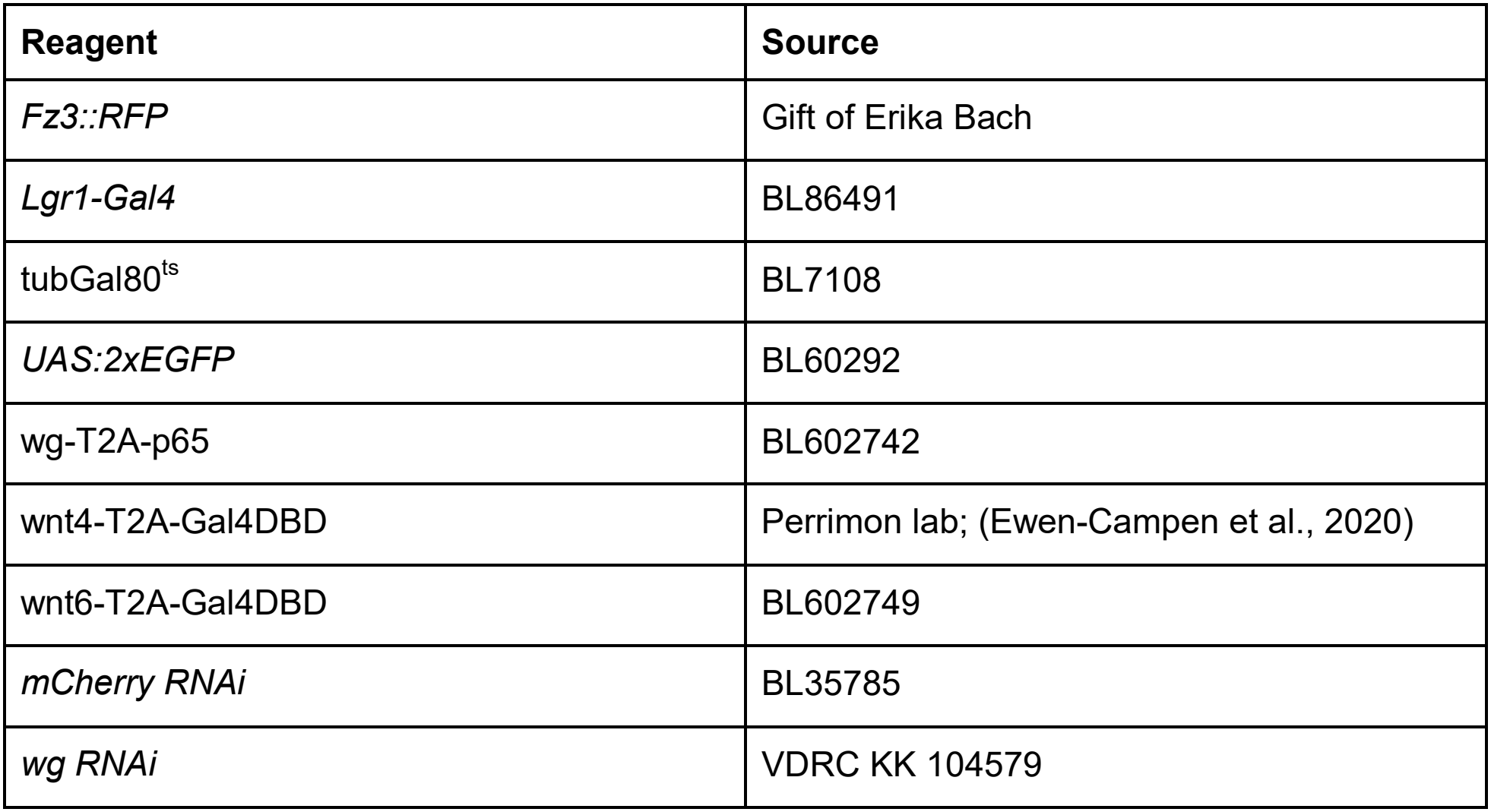
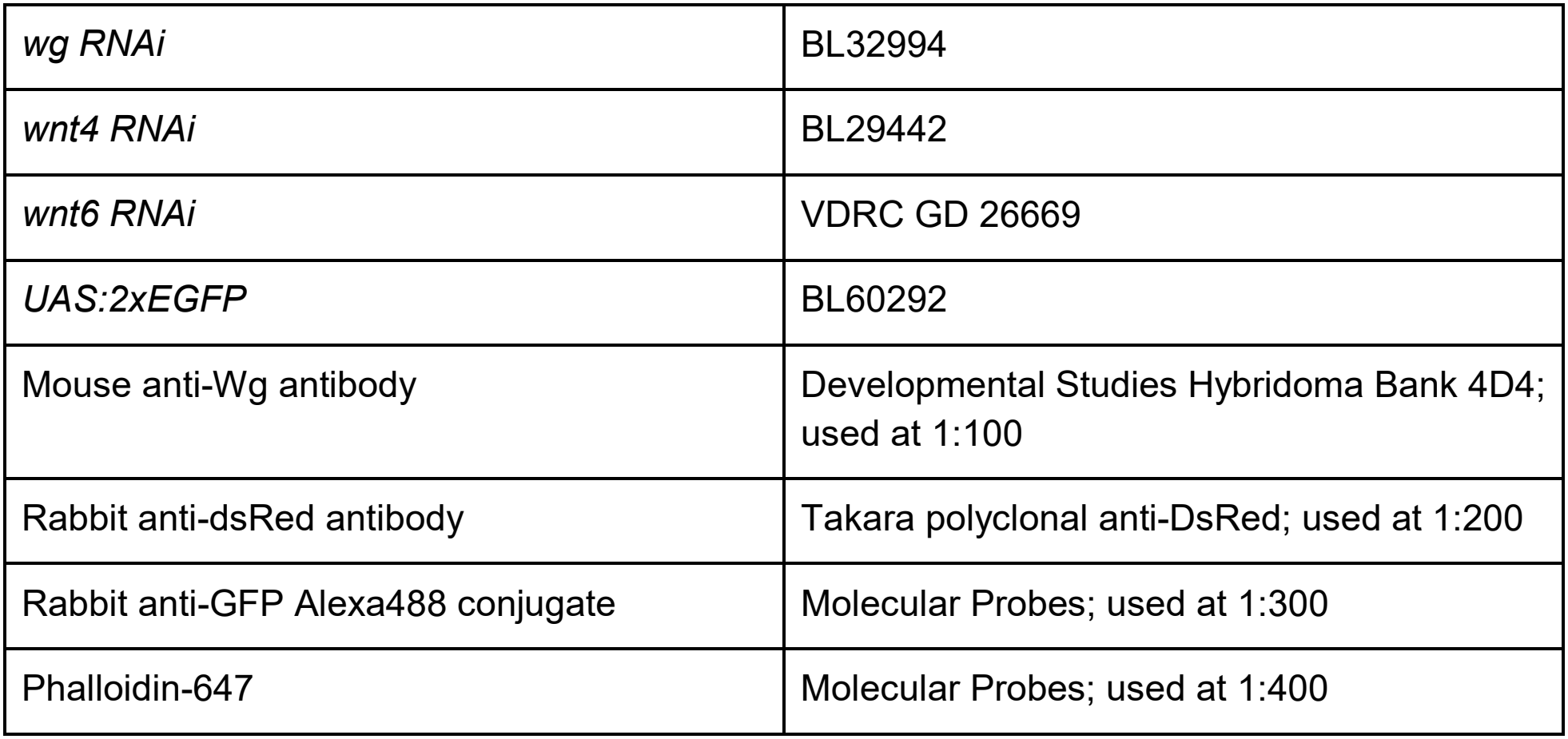

| **Reagent** | **Source** |
|---|---|
| *Fz3::RFP* | Gift of Erika Bach |
| *Lgr1-Gal4* | BL86491 |
| tubGal80<sup>ts</sup> | BL7108 |
| *UAS:2xEGFP* | BL60292 |
| wg-T2A-p65 | BL602742 |
| wnt4-T2A-Gal4DBD | Perrimon lab; (Ewen-Campen et al., 2020) |
| wnt6-T2A-Gal4DBD | BL602749 |
| *mCherry RNAi* | BL35785 |
| *wg RNAi* | VDRC KK 104579 |
| *wg RNAi* | BL32994 |
| *wnt4 RNAi* | BL29442 |
| *wnt6 RNAi* | VDRC GD 26669 |
| *UAS:2xEGFP* | BL60292 |
| Mouse anti-Wg antibody | Developmental Studies Hybridoma Bank 4D4; used at 1:100 |
| Rabbit anti-dsRed antibody | Takara polyclonal anti-DsRed; used at 1:200 |
| Rabbit anti-GFP Alexa488 conjugate | Molecular Probes; used at 1:300 |
| Phalloidin-647 | Molecular Probes; used at 1:400 |

## Literature Cited

Barrio, L. and Milán, M. (2020). Regulation of Anisotropic Tissue Growth by Two Orthogonal Signaling Centers. Dev Cell 52, 659–672.e3.

Clevers, H. and Nusse, R. (2012). Wnt/β-catenin signaling and disease. Cell 149, 1192–1205.

Ewen-Campen, B., Comyn, T., Vogt, E. and Perrimon, N. (2020). No Evidence that Wnt Ligands Are Required for Planar Cell Polarity in Drosophila. Cell Reports 32, 108121.

Ewen-Campen, B., Joshi, N., Hermon, A. S., Thakkar, T., Zirin, J. and Perrimon, N. (2024). A collection of split-Gal4 drivers targeting conserved signaling ligands in Drosophila. G3: Genes, Genomes, Genet. 15, jkae276.

Ewen-Campen, B., Chen, W., Tattikota, S. G., Liu, Y., Hu, Y. and Perrimon, N. (2026). The Drosophila proventriculus lacks stem cells but compensates for age-related cell loss via endoreplication-mediated cell growth. Nat. Commun. 17, 2086.

Hu, Y., Kalina, J., Veal, A., Ewen-Campen, B., Porter, T., Song, J., Luo, Y., Huang, K., Goutte-Gattat, D., Brown, N. H., et al. (2026). FlyAnatoView: visualization of Drosophila single-cell RNA-seq datasets on anatomographs. G3: Genes, Genomes, Genet. jkag309.

King, D. G. (1988). Cellular organization and peritrophic membrane formation in the cardia (Proventriculus) of Drosophila melanogaster. J. Morphol. 196, 253–282.

Liu, Y., Li, J. S. S., Rodiger, J., Comjean, A., Attrill, H., Antonazzo, G., Brown, N. H., Hu, Y. and Perrimon, N. (2021). FlyPhoneDB: an integrated web-based resource for cell–cell communication prediction in Drosophila. Genetics 220, iyab235.

MacDonald, B. T., Tamai, K. and He, X. (2009). Wnt/beta-catenin signaling: components, mechanisms, and diseases. Developmental Cell 17, 9–26.

Nusse, R. and Clevers, H. (2017). Wnt/β-Catenin Signaling, Disease, and Emerging Therapeutic Modalities. Cell 169, 985–999.

Qadiri, M., Liu, Y., Kim, A.-R., Han, M., Zhou, E., Veal, A., Lu, T.-C., Li, H., Hu, Y. and Perrimon, N. (2025). FlyPhoneDB2: A computational framework for analyzing cell-cell communication in Drosophila scRNA-seq data integrating AlphaFold-multimer predictions. Comput. Struct. Biotechnol. J. 27, 2814–2822.

Sawyer, J. K., Cohen, E. and Fox, D. T. (2017). Interorgan regulation of Drosophila intestinal stem cell proliferation by a hybrid organ boundary zone. Development 144, 4091–4102.

Singh, S. R., Zeng, X., Zheng, Z. and Hou, S. X. (2011). The adult Drosophila gastric and stomach organs are maintained by a multipotent stem cell pool at the foregut/midgut junction in the cardia (proventriculus). Cell Cycle 10, 1109–1120.

Tian, A., Benchabane, H., Wang, Z. and Ahmed, Y. (2016). Regulation of Stem Cell Proliferation and Cell Fate Specification by Wingless/Wnt Signaling Gradients Enriched at Adult Intestinal Compartment Boundaries. Plos Genet 12, e1005822.

Zhu, H., Ludington, W. B. and Spradling, A. C. (2024). Cellular and molecular organization of the Drosophila foregut. Proc. Natl. Acad. Sci. 121, e2318760121.

